# Neural substrates of social perception and decision-making after stroke

**DOI:** 10.64898/2026.12.14.773916

**Authors:** Marta Granadeiro, Pedro Nascimento Alves, Leonel Garcia-Marques, Teresa Pinho e Melo, Isabel Pavão Martins

**Affiliations:** Laboratório de Estudos de Linguagem, Centro de Estudos Egas Moniz, Faculdade de Medicina da Universidade de Lisboa, Portugal; Gulbenking Institute of Molecular Medicine, Lisbon, Portugal; Serviço de Neurologia, Departamento de Neurociências, ULS Santa Maria, Lisbon, Portugal; CICPSI, Faculdade de Psicologia da Universidade de Lisboa, Portugal

**Keywords:** Stroke, Decision-making, Social cognition, Neuroimaging, Game Theory

## Abstract

**Background:** Behavioural changes are a frequent consequence of stroke that has a large impact on social functioning. Integrating contextual information about others and updating decision-making in response to new information are essential cognitive aspects of flexible social behaviour, however, its neuroanatomical underpinnings have been mainly derived from localisationist views of brain function and correlational data.

**Methods:** We developed a two-alternative forced choice task assessing sensitivity and response bias to facial trustworthiness, and adapted a well-known game task (Trust Game) from Game Theory as a model of social interaction. We manipulated information about others (face and behavioural descriptions) and measured their influence on investment decisions in the Trust Game. We recruited 89 patients with acute stroke and 36 healthy controls to investigate brain regions and white matter connections necessary for (i) social perception, namely facial trustworthiness perception, (ii) social cue integration for decision-making and (iii) updating in response to new information.

**Results:** We found that lesions to the right fronto-opercular and anterior temporal regions resulted in biased perceptions of facial trustworthiness (*p<*.05, FWE-corrected). Lesion to the left globus pallidus and putamen caused greater reliance on facial information. Disconnection of lateral and medial long-range fibres and medial frontal interhemispheric fibres resulted in impaired updating in response to negative congruent information (*p<*.05, FWE-corrected).

**Conclusions:** Our findings extend previous localisationist accounts of social decision-making and provide evidence for the importance of white matter for these functions. Our results provide anatomical candidate regions for signalling patients at risk of behavioural impairments after stroke.

## Introduction

Stroke is a leading cause of death and disability worldwide^1^. Behavioural changes represent a highly prevalent long-term consequence of stroke that is thought to result from impaired social cognitive functions^2^ that remain poorly understood and underdetected in patients with stroke^2,3^.

Social decision-making is often constrained by how we perceive others by inferring personality traits from information about them^4^. Trait inference from faces is a fast, implicit process^5^ that exerts strong influence on how we behave^6^ and prevails even after interventions to reduce its influence.^7^ However, beliefs about others are rarely based on a single source of information therefore it is pivotal to study how we integrate different sources of information for decisions. Indeed, studies have shown that when individual faces are paired with behavioural descriptions, the latter override the effect of facial cues on decision-making.^8–10^ One proposed hypothesis is that facial information is less diagnostic of other’s behaviour compared to behavioural descriptions^11^, thus influencing less the decision^8,9^. The relative overvaluation of facial perception, which is weakly related to actual behaviour^12^, has had a dramatic social impact^13^ and may be common in patients with stroke who display inadequate social behaviour.

Similarly, changing prior decisions to new information (updating) is essential to adaptive and flexible social behaviour. Behavioural evidence shows that the magnitude of updating is also linked to the differential reliance on new information compared to previous information^14^. Hence, overvaluing the importance of facial cues may also hamper the adjustment of behaviour to new information about others contributing to context-insensitive behaviour.

Measuring mechanisms of social behaviour in experimental settings is challenging, nevertheless, experimental tasks derived from Game Theory have been used to simulate constraints and computations required for social decision-making.^15^ Game theory focuses on the study of optimal decision models where one individual has to interact with another.^16^ The study of subjects participating in these game tasks resulted in a network of brain regions associated with the influence of information integration on behaviour^17^: frontal medial and lateral regions and the striatum^18^. However, the specific contribution of each of these regions remains largely undefined and despite the implicit suggestion of communication between regions within the network, this model is mostly based on a localisationist view of function in which evidence about the functional effects of disrupted connection between network nodes is lacking.

In this study we aimed to investigate the neural basis of social information integration and its use for decision. To achieve it, we studied patients who suffered acute stroke, using a modified version of a game task and we examined cortical regions and white matter tracts necessary for (1) the inference of trustworthiness from faces, (2) the integration of different sources of social information for decision-making and (3) changes in decisions based on novel social information. This approach provided structural anatomical grounding for a network mainly derived from a localisationist framework and offered insights into the cognitive impairments in social decision-making in patients with stroke that may affect their social functioning.

## Method

This study adheres to the STROBE reporting guidelines for observational studies.

### Participants

Recruitment took place in the stroke unit of a university hospital (ULS Santa Maria) in Lisbon, from January of 2023 to September of 2025. The inclusion criteria were 1) first ever episode of stroke, 2) evaluation in the acute phase (less than a month after onset), 3) a visible lesion on brain imaging studies and 4) Caucasian ethnicity. The latter resulted from evidence showing ethnic and cultural differences in person perception.^19^ Exclusion criteria was 1) decreased level of consciousness, 2) delirium at the time of assessment^20^, 3) previous brain lesion or psychiatric disorder (except treated depression), 4) comprehension impairments (assessed with the Token Test), 5) decreased visual acuity disorder precluding the application of the study tasks, 6) impairment in face perception (assessed with the Benton Face Recognition test) and 7) bilateral lesions. Imaging data was extracted either from brain CT or MRI that all patients undertook as part of the hospital clinical procedures.

Healthy controls were recruited amongst patient’s family members, hospital staff and at a day care centre in Lisbon. Inclusion criteria was 1) normative scoring in the Montreal Cognitive Assessment (MoCA), 2) Caucasian ethnicity. Exclusion criteria was 1) history of brain lesion or psychiatric disorder (except treated depression), 2) decreased visual acuity precluding the application of the study tasks and 3) subjective cognitive complaints (directly asked to each participant).

### Procedure

The study was approved by the local Ethics Committee (ID Ref. number 312/21) and informed consent was mandatory for participation, in accordance with the Declaration of Helsinki. All patients undertook a trait inference task, a neuropsychological assessment and the Trust Game tasks. Experimental tasks were computerised and programmed in OpenSesame.^21^ The total duration of the procedure was 1 hour and 20 minutes. Healthy controls performed the trait inference task, a neuropsychological screening and the Trust Game.

#### Neuropsychological and clinical assessment

We included two tests of memory (California Verbal Learning Test and Logical Memory), three of executive function (Trail Making Test B, Digit Span backwards and the Stroop interference), two of attention (Trail Making Test A and Digit Span forward) and two of language (Snodgrass & Vanderwaart Naming Test and Token Test). Face perception was assessed using Benton Face Recognition test (BFR). Mean scores for each test were corrected for age and educational level in the form of z-scores (summarised in Supplementary Table 1). Impairment in BFR was an exclusion criteria for the study tasks, as well as, impairment in the Token Test.

For all participants we also collected age, educational level, sex and handedness. Additionally, for the patients’ sample we also collected scores of the National Institute of Health – Stroke Scale (NIHSS) at admission, time from stroke onset (days) and type of stroke.

#### Stimuli

We chose 40 coloured photographs of faces with a neutral expression from the Chicago Face Database.^22^ We selected the 20 faces rating highest on trustworthiness (*M* = 4.33 ±0.17 and the 20 faces rating lowest on trustworthiness (*M* = 2.52 ±0.16) based on the validated data measuring perceived trustworthiness in a 7-point Likert scale, ranging from 1 (not at all trustworthy) to 7 (very trustworthy) and balanced for sex.

Additionally, we selected 40 previously validated descriptions of trustworthy and untrustworthy behaviour, rated in a 11-point Likert scale, ranging from 1 (not at all trustworthy) to 11 (very trustworthy).^23^ We chose 15 ‘trustworthy sentences’ (*M* = 8.9 ±0.29, e.g. *“They found a lost wallet and handed it to the police”*), 15 ‘untrustworthy’ sentences (*M* = 2.4 ±0.62, e.g. “*They pretended to use crutches so they could skip the queue*”) and 10 ‘neutral’ sentences (meaning sentences that were not diagnostic of trustworthiness, such as “*They looked outside the window and saw it was raining*”, *M* = 6± 0.14). Sentences were used on the sentence condition task, paired with facial stimuli.

#### Trait inference task

Each trial started with a fixation circle in a white background for 500ms, followed by a coloured photograph of a face. Participants were asked if the person they saw was trustworthy or not (‘Yes’/ ‘No’ answer). They were also instructed that there were no correct or incorrect answers and that although they did not have a time limit to respond they should respond based on their first impression. The face stimuli stayed in the screen until the patient answered. Each participant saw the same forty faces. The task approximate duration was 10 minutes.

In our task, a hit represented a ‘yes’ response to a ‘trustworthy’ face. We used Signal Detection Theory to examine *Dprime* and *Criterion* measures. *Dprime* corresponds to sensitivity or ability to discriminate ‘trustworthy’ from ‘untrustworthy’ faces, with higher values of *Dprime* meaning better sensitivity, where FA is the number false alarms (answering ‘yes’ to a ‘untrustworthy’ face)). *Criterion* (or *C*), corresponds to the response bias, with positive values (*C*>0) meaning a tendency to answer ‘No’ (conservative bias) and negative values (*C*<0) meaning tendency to answer ‘Yes’ (liberal bias). Often the optimal *Criterion* value is 0, which balances lowest rate of false alarms with highest rate of hits. As both positive or negative deviations from the optimal Criteria represent altered response bias, we also included absolute values of *Criterion* as an outcome of this task.

#### Trust Game baseline condition

We adapted the Trust Game paradigm^24^(Fig. 1A), in which a trustor (player 1) is endowed with 10 euros. They must decide whether to keep all the money or to invest a part of it in a trustee (player 2). They know that this initial investment is tripled before being sent to the trustee and that the trustee may or may not reciprocate their investment. All participants had to decide how much of the 10 euros they wanted invest in each of the other players. All tasks started with an example and were explained until the participant was satisfied.

**Fig. 1.**
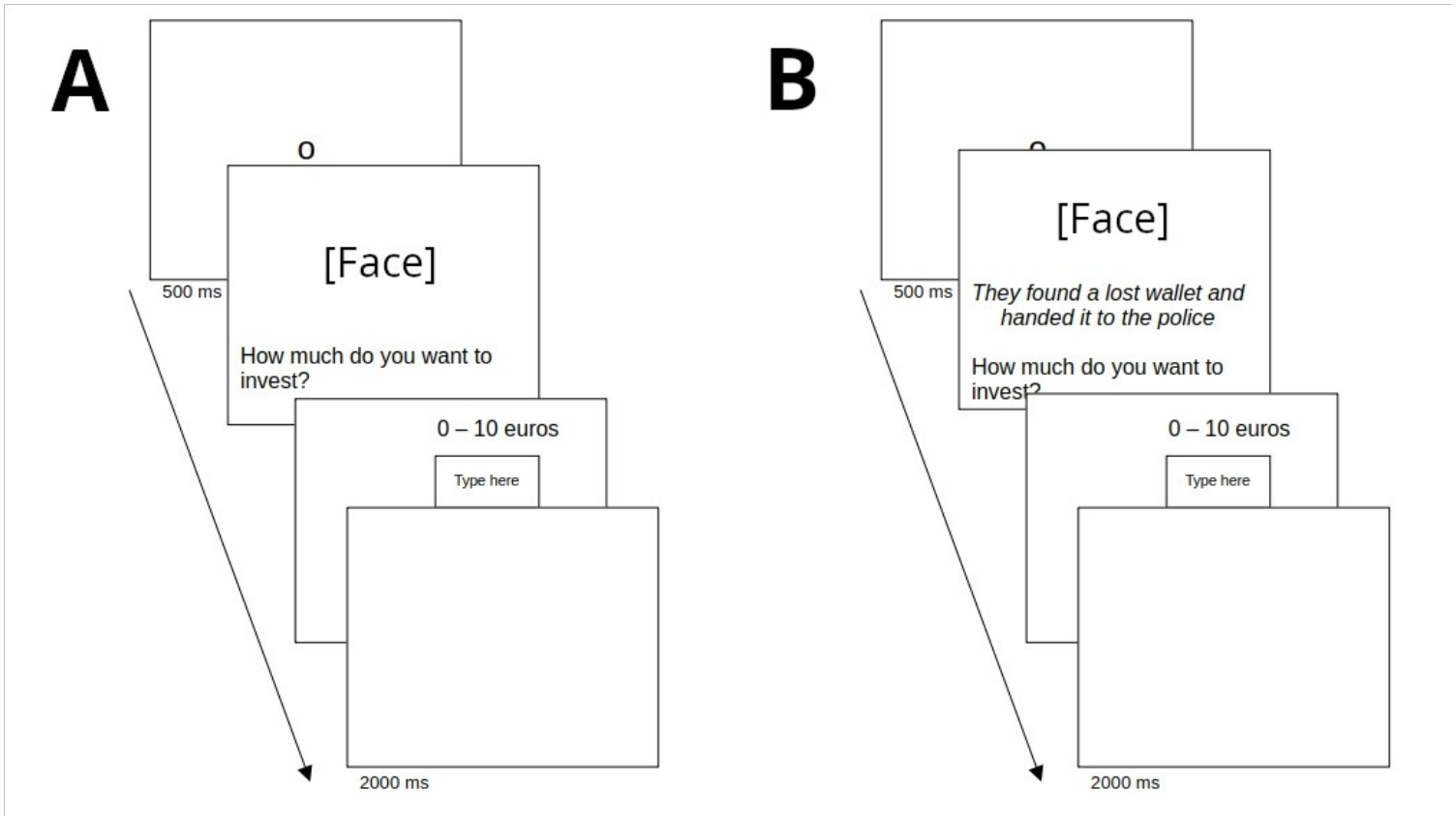
Trust Game Tasks. (a). Trustor baseline condition task. (b). Trustee baseline condition task. (c). Trustor sentence condition task. (d). Trustee sentence condition task.

We added a face stimulus representing the other player to this original version that could be either ‘trustworthy’ or ‘untrustworthy based on participant’s previous rating in the trait inference task. The amount invested as trustor was measured.

#### Trust Game sentence condition

This task was similar to the baseline condition but a behavioural description, which could be ‘trustworthy’, ‘untrustworthy’ or ‘neutral’, was paired with each face stimuli (Fig. 1B). Again, participants had to decide how much money they would invest. Both informations stayed in the screen until an answer was given. The task started with an example and was explained until the participant was satisfied. Faces presented were the same as in the baseline condition task.

### Statistical analysis of behavioural data

All behavioural analysis were conducted in R.^25^

To assess the relative importance of each social cue (face vs. sentence) we computed, for each patient, the difference between each cue’s relative weight, i.e. their relative influence on investment (controlling for the effect of the other cue)^26^.:

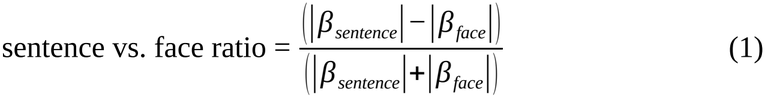

Wherein, each *β* corresponds to the slope coefficient of each type of information (difference between investment in ‘trustworthy’ vs. ‘untrustworthy’ for face and for sentence) computed in individual multiple linear regressions. Ratio varies between −1 and 1, with positive values meaning higher reliance on sentence information and negative values meaning higher reliance on facial information. This behavioural measure was then used in the structural lesion and structural disconnection analysis.

For measuring updating to new information, we computed ‘change’ scores^10^.

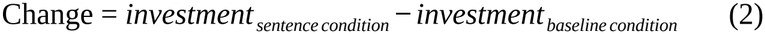

Positive values of change meant increases in investment from the baseline condition to the sentence condition and negative values meant decreases in investment from the baseline condition to the sentence condition.

To assess the impact of other cognitive impairments on information integration and updating, we tested whether performance on the standard neuropsychological tests was a predictor of behavioural measures of the experimental tasks. We computed a composite for memory, executive function and attention domains by averaging standardised scores from the tests of each domain (Supplementary Table 1). We performed a multiple regression with the three composites as predictors of the behavioural measures of interest.

Finally, when voxels were significantly associated with either sentence vs. face ratio or change scores, we compared the performance of patients with lesions to those voxels (stroke lesioned) with patients without lesion to those voxels (stroke controls) and with healthy controls (HC). We performed a linear regression with group (stroke lesioned, stroke controls and HC) as predictor of behavioural measures to assess effect sizes. We also included a comparison between stroke lesioned and stroke control patients that also included lesion volume as a predictor of behavioural scores.

### Structural lesion analysis

MRI images were either acquired in a Philips Achieva 3.0 T or Philips Intera 1.5 T scanner. CT images were acquired in a Philips Brilliance 64-channel scanner. We used the diffusion-weighted imaging as the sequence of reference in MRI. Both CT and MRI images were used to perform the manual delimitation of stroke lesions on axial slices with a thickness of 3 mm. Proportion of CT/MRI scans was 38/51.

All brain images were normalised to Montreal Neurological Institute (MNI) 152 space using FMRIB Software Library (FSL) software.^27^ In MRI images, T1 was used as the reference for registration. Firstly, we performed a linear registration with an affine transformation (12 degrees of freedom) using FLIRT function, followed by a nonlinear registration using FNIRT function. For CT images, we also performed a linear registration with the same parameters as described before, using the CT-derived MNI152 template. Resulting deformation fields were applied to the segmented lesions. All lesion masks were binarised at a threshold of 0.5 and subsequently used in the analysis.

We followed recent suggestions for hemispheric separation due to the “partial injury problem” for both voxel-based structural lesion and disconnection analysis.^28^ We analysed separately left and right stroke lesions and excluded bilateral lesions (joint left and right hemisphere analysis is in Supplementary Material, Results from joint analysis). We used the function *randomise* from FSL to perform a non-parametric two-sample t-test with 5000 permutations. We implemented a threshold-free cluster enhancement (TFCE) and the obtained *p v*alues were family-wise error (FWE) corrected. *P* values lower than .05 after multiple comparison correction were considered significant. Lesion volume was always included as a nuisance variable, other demographic variables were included only when correlated with task scores (see Supplementary Table 2).

Small-disease burden was also measured for all patients. We used the Age-Related White Matter Changes (ARWMC) that assesses white matter changes and small-vessel lesions of the basal ganglia in two separate scales ranging from 0 (no lesions) to 3 (confluent lesions).

### Structural disconnection analysis

Based on each patient’s binarised lesion mask, which had already been segmented for the structural lesion analysis, we used the BCBtoolkit^29^ to generate probabilistic maps of white matter disconnection for each patient. These probabilistic (disconnectome) maps were derived from 7 T diffusion-weighted imaging of 178 healthy participants from the “Human Connectome Project”, by tracking fibres that passed through each lesion^30^. The maps were thresholded at 0.5 meaning that the white matter anatomy corresponded to that of more than 50% healthy subjects^29^ and they were also binarised.

Again, analysis was performed separately for left and right stroke lesion (joint analysis in Supplementary Material, Results from joint analysis). We used *randomise* function of FSL to perform a non-parametric two-sample *t*-test with 5000 permutations, as we did for the structural lesion analysis. We applied TFCE and *p* values were FWE-corrected. We considered as significant *p* values lower than 0.05. Nuisance variables in the model were the same as for the structural lesion analysis.

## Results

One hundred and twenty-two patients were recruited. 33 patients were excluded: ten had an impairment in face perception, four had a previous lesion in the scan, five answered all ‘yes’ or all ‘no’ in the inference trait task, three had no visible lesion in the scan, three had a comprehension impairment the precluded participation in the tasks, two had bilateral lesions, four presented a decreased level of consciousness during assessment, one asked to interrupt the participation and one was not Caucasian. Final sample was 89 patients. Lesion overlap maps and disconnectome overlap maps are shown in Fig. 2. Patient demographic and clinical descriptions are in Table 1.

**Fig. 2.**
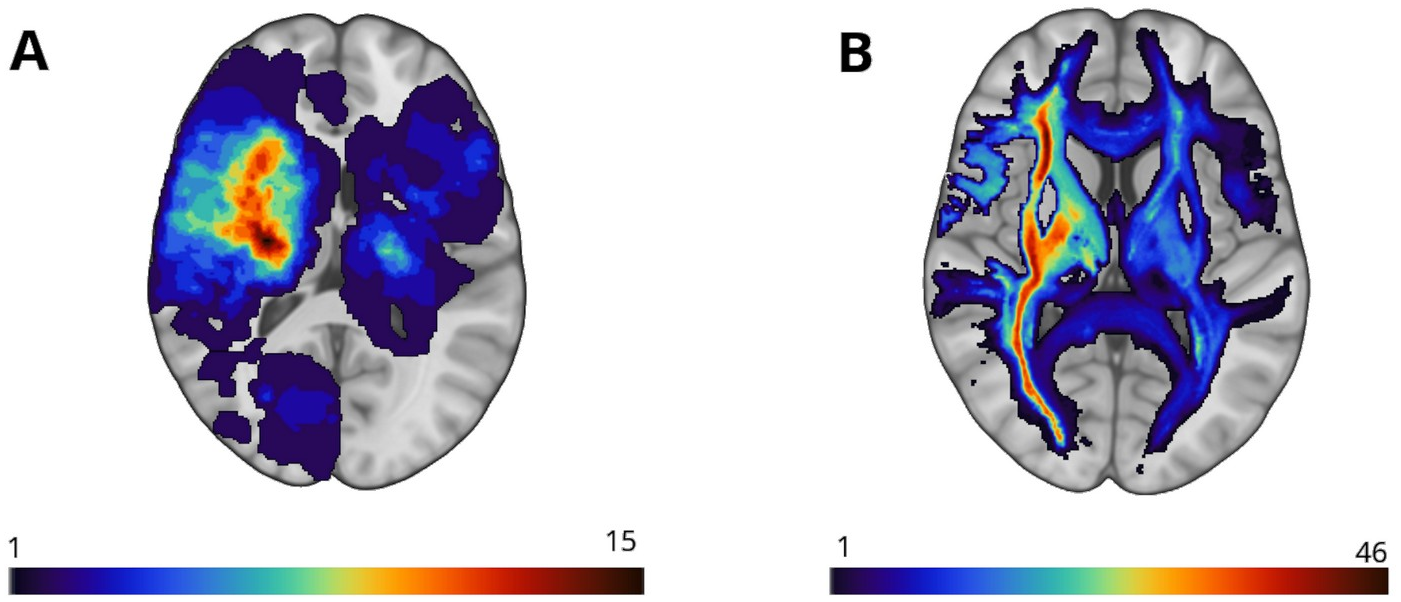
Whole-brain overlap maps (a) lesion overlap map and (b) disconnectome overlap map. Colour bars indicate number of patients.

**Table 1.** Demographic, clinical and neuroimaging features.

|  |  | Patients<br>(*n* = 89) | Healthy controls<br>(*n* = 36) | *p* value |
|---|---|---|---|---|
| **Demographic features** | Age, mean (SD) | 62.7 (13.9) | 71.4 (8.7) | **<.001** |
|  | Education, mean (SD) | 9.4 (5.1) | 10.6 (5.0) | .24 |
|  | Sex F/M, *n* | 36/53 | 28/8 | **<.001** |
|  | Handedness R/L, *n* | 85/4 | 32/4 |  |
| **Clinical features** | Type of stroke, Isch/ICH<sup>a</sup> | 82/9 | - |  |
|  | NIHSS<sup>b</sup> at admition, median [IQR] | 6 [8] | - |  |
|  | Time from onset to assessment, median days[IQR] | 4 [3] | - |  |
| **Neuroimaging features** | Lesion volume, voxels | 17786.7 | - |  |
|  | ARWMC<sup>c</sup> white matter, median [IQR] | 0 [1] | - |  |
|  | ARWMC<sup>c</sup> basal ganglia, median [IQR] | 0 [0] | - |  |

*Note:* <sup>a</sup>Ischaemic/Intra-Cerebral Haemorrhage; <sup>b</sup>NIHSS - National Institutes of Health Stroke Scale; <sup>c</sup>ARWMC = age-related white matter changes.

45 healthy controls were recruited. Nine healthy controls were excluded: two were excluded due to previous relevant neurological condition (epilepsy and stroke) and seven were excluded due to having a MoCA score bellow normative data (adjusted for age and education level). Final healthy control sample was 36.

Confirming the manipulation check of the overriding effect of behavioural descriptions in our task, results from the healthy control sample showed that absolute values of *β* estimates were higher for sentence information as compared to facial information (F(1, 50) = 217.60, p<.001, η^2^ = .81, 95% CI[.74, 1.00] – Fig. 3).

**Fig. 3.**
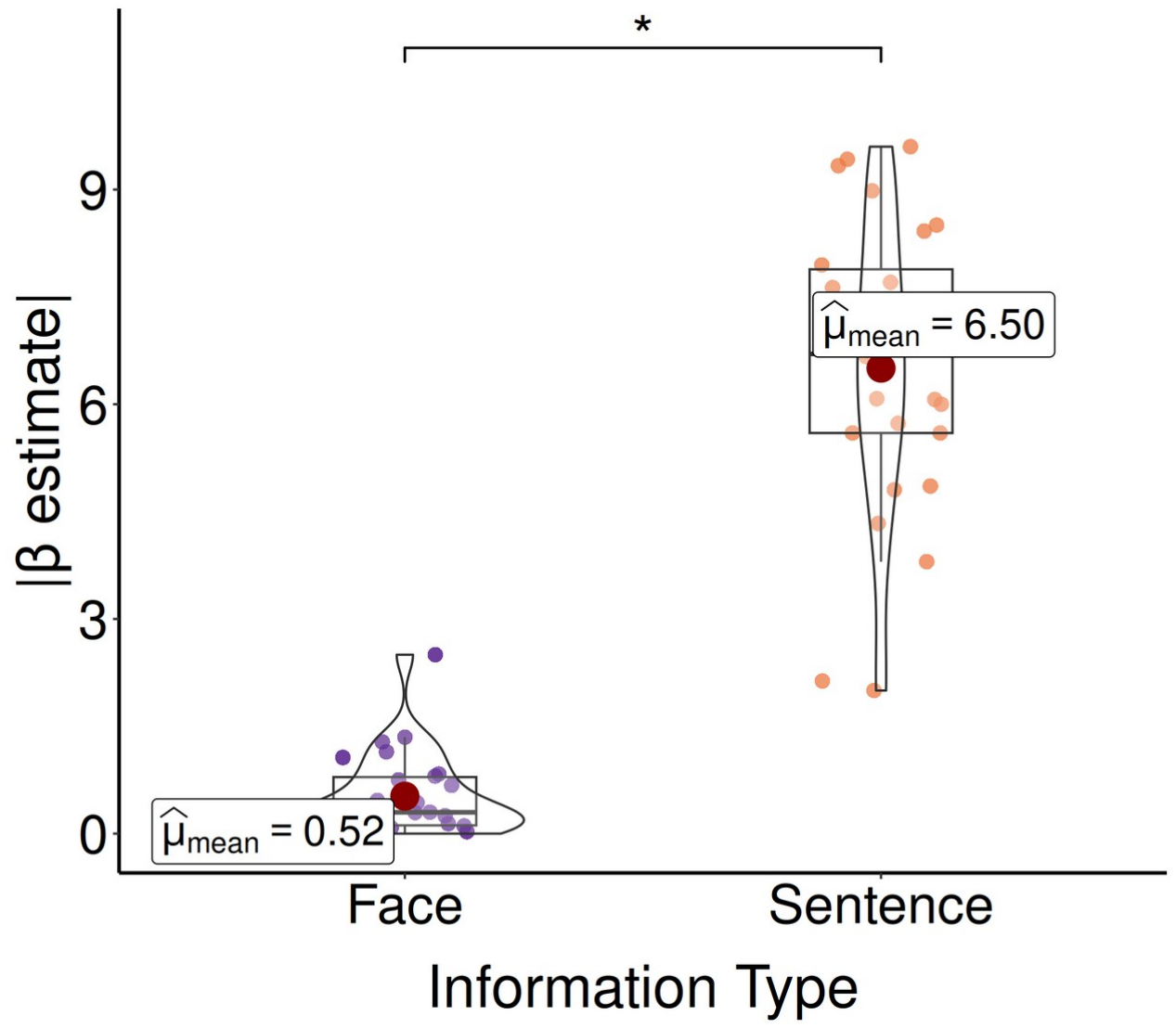
Differences in the absolute value of *β*_estimates_ between each type of information in healthy controls.* *p<*.001.

### Trait inference

We found that lesioned voxels in the right IFG, AI and the superior portion of the temporal pole were associated with increases in absolute *Criterion* values (*p<*.05, FWE-corrected – Fig. 4A). We also found that disconnection of white matter tracts underlying the right IFG were associated with increases in absolute *Criterion* (*p<*.05, FWE-corrected – Fig. 4B). Memory, executive and attention scores were not significant predictors of absolute *Criterion* values (*p =* .78, *p =* 0.70 and *p =* .09, respectively). Similarly, scores of ARWMC subscales were not significant predictors of *Criterion* (white matter change: *p =* .78 and small-vessel lesion of basal ganglia: *p =* .59).

**Fig. 4.**
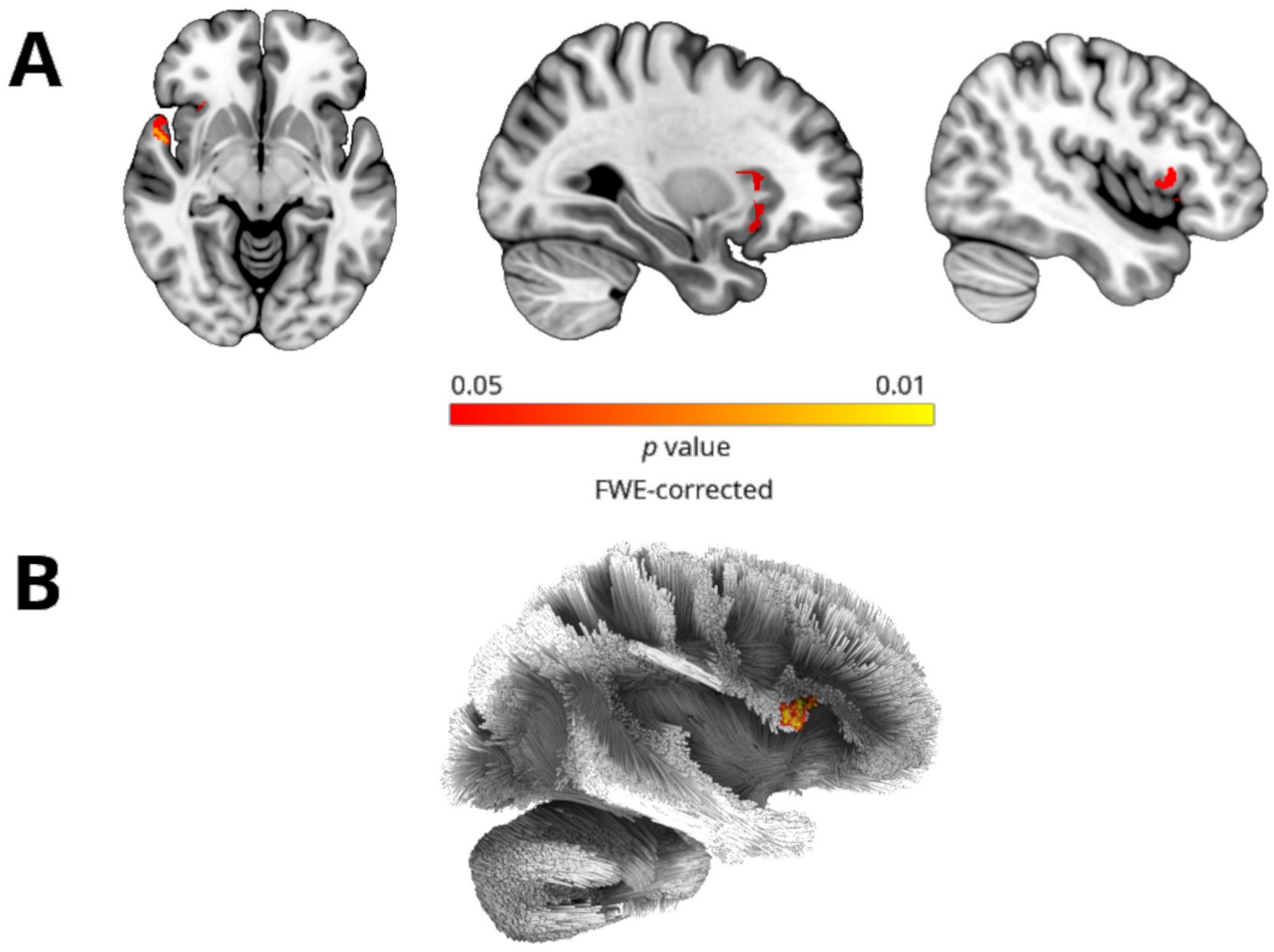
Statistical maps of (a) regions and (b) disconnection significantly associated with increases in absolute *Criterion* values. Hot colours represent positive direction of associations.

Lesioned voxels in the left anterior corona radiata were significantly associated with lower scores of *Dprime* (*p<*.050, FWE-corrected – Supplementary Fig. 1).

### Trustor sentence condition

We found that lesion of the left globus pallidus interna and putamen resulted in a lower sentence vs. face ratio (*p <* .05, FWE-corrected, Fig. 5A). Memory, executive and attention scores were not significant predictor of sentence vs. face ratio (*p =* .53, *p =* .87 and *p =* .60, respectively). Again, ARWMC subscales also failed to be significant predictors of the sentence vs. face ratio (white matter change: *p =* .84 and small-vessel lesion of basal ganglia: *p =* .84). Crawford-Howell t-test for single-case analysis showed that all patients with lesions overlapping these regions had significantly lower scores of sentence vs. face ratio (at one-tailed 5% significance level) compared to stroke controls (Fig. 5B).

**Fig. 5.**
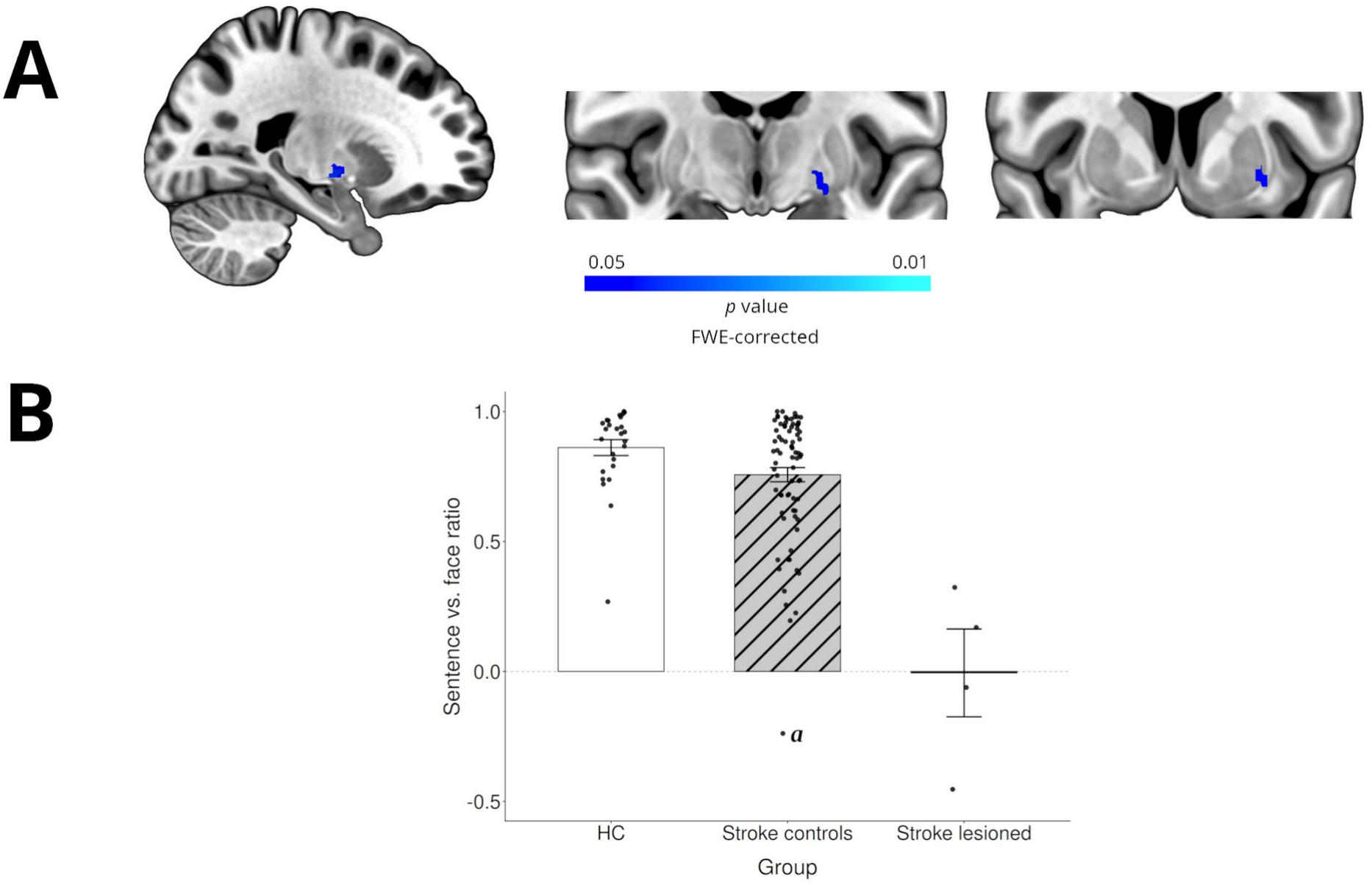
**A.** Statistical map of regions and disconnection associated with lower sentence vs. face ratio. Cold colours represent negative direction of association. **B.** Sentence vs. face ratio scores for HC, stroke controls (patients without lesion of the significant voxels) and stroke lesioned (patients with lesion of the significant voxels). Patient signalled with “***a****”* has a lesion overlapping with significant voxels on the contralateral hemisphere (Supplementary Fig. 2).

Additionally, we found that disconnection of the forceps minor, left cingulum and right frontal and parietal regions, overlapping with the anterior segment of the arcuate fasciculus, was associated with less negative change on investment when an ‘untrustworthy’ sentence was added to a ‘untrustworthy’ face (*p<*.05, FWE-corrected, Fig. 6A). Patients with disconnection of these tracts had significantly lower scores of change compared to both stroke controls and healthy controls with large effect sizes (Cohen’s d = −1.03, 95% CI[−1.51, −0.55] and Cohen’s d = −1.37, 95% CI[−1.94, - 0.81], respectively – Fig. 6B). There were no differences in change between stroke controls and HC (p = .32). Additionally, proportion of disconnected voxels overlapping with these regions was a significant predictor of change in this condition (F(2, 78) = 6.23, p = .01, Adjusted R^2^ = .12), even when also accounting for lesion volume (p = .53). Again, memory, executive and attention scores were not predictors of change (*p =* 23, *p =* .60 and *p =* .47, respectively). ARWMC subscales also failed to be significant predictors of change (white matter change: *p =* .21 and small-vessel lesion of basal ganglia: *p =* .05).

**Fig. 6.**
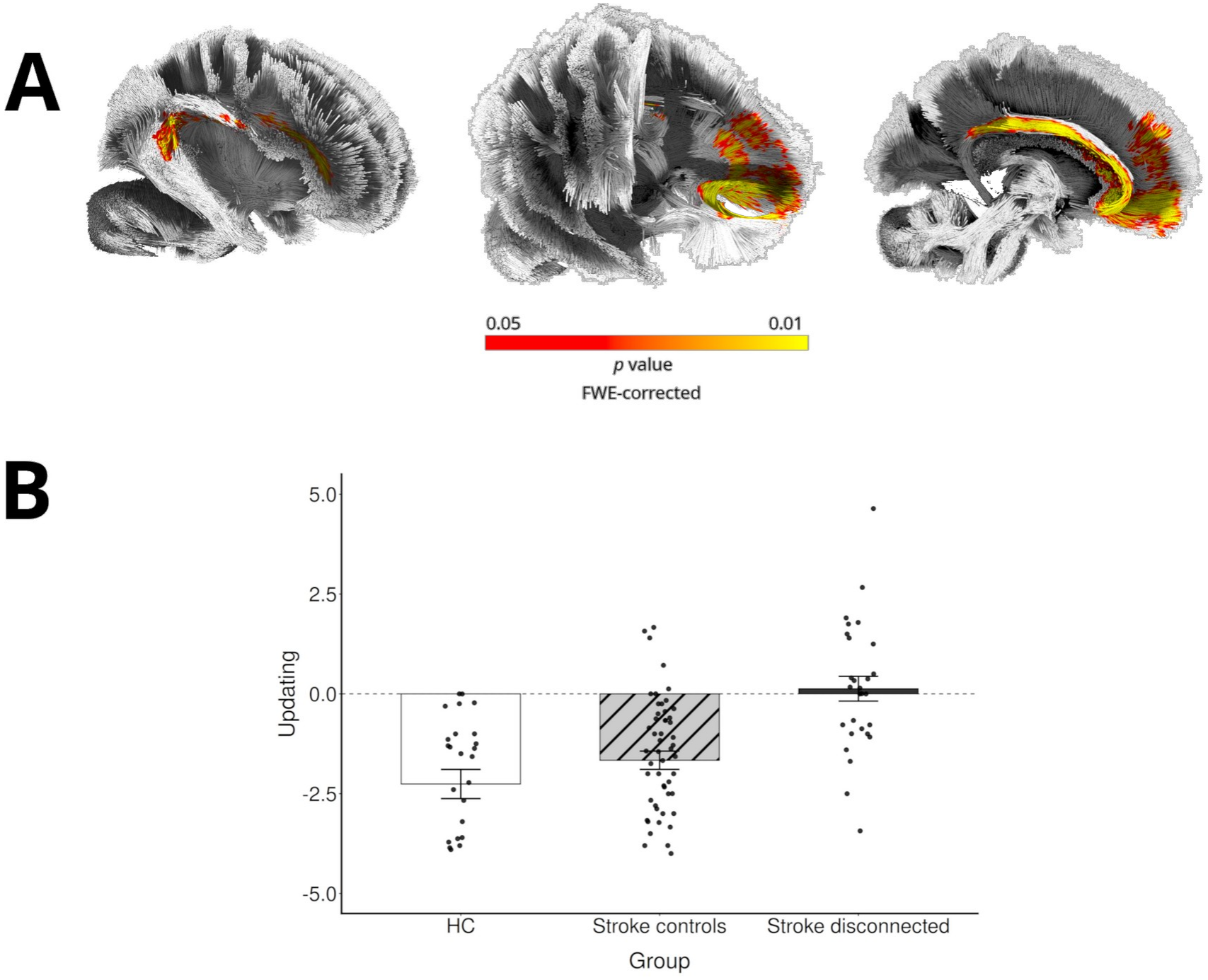
**A.** Statistical map showing disconnection of the anterior segment of the right arcuate fasciculus, forceps minor and left cingulum associated with positive change when an ‘untrustworthy’ face was later paired with an untrustworthy sentence. Hot colours represent positive direction of associations. **B.** Change scores for HC, stroke controls (patients without disconnection of the significant voxels) and stroke lesioned (patients with disconnection of the significant voxels).

## Discussion

In this study, we aimed to understand the contribution of both grey and white matter damage to impairments in social information integration and updating in patients with stroke. By disentangling facial social perception from social decision-making we reported three main findings. Firstly, lesion of the right AI, IFG and the temporal pole resulted in a tendency to perceive others as either mostly trustworthy or mostly untrustworthy. Secondly, we found that lesion of the left globus pallidus interna and putamen was associated with a relative overvaluation of facial information compared to behavioural descriptions. Finally, we found that lesions disconnecting lateral and medial frontal with parietal regions, as well as, homologous mPFC region caused a specific impairment in changing decisions based on novel more reliable negative information.

In this study, *Criterion* represented the decision threshold defining whether a stimuli matched the internal representation of trustworthiness. Interestingly, we found that lesion to the AI, IFG and superior temporal pole resulted in general shifts from the optimal *Criterion* (unbiased). Our results, suggest that these regions may be necessary for stabilising the decision threshold and its lesion may give rise to biased perceptions that could be either mainly over-suspicious or over-trusting. This is in line with previous studies, showing that neuronal activity of AI and IFG was associated with the decision moment in perceptual tasks^31^ and with accumulating sensory evidence for decision.^32^ Conversely, activation of the temporal pole in perceptual tasks has been linked to supplying the learned internal representations of traits to decisional brain areas^33^. Importantly, disability after stroke often entails reliance on others for activities of daily living, and biased social perception may impact on adherence to medication and cooperation with caregivers, or increase vulnerability to deception or abuse.

In our study, we replicated findings in the healthy control group in which behavioural descriptions were more relied on for decision as compared to facial information, when presented simultaneously^10,11^. In patients, however, we found that lesions to the left globus pallidus interna (GPi) and putamen resulted in an over-reliance on facial information for decision-making relative to a more diagnostic source of information (behavioural descriptions). This finding is in accordance with a proposed role of the GPi and putamen in encoding of contextual information for decision-making^34,35^. Specifically, the striatum has been associated not only with signalling overall reward value of a choice but also in encoding its value as a function of task goal^35^. Moreover, it has been suggested that its communication with medial prefrontal regions is responsible for decision-value computations that influence social decision-making^36,37^. Similarly, in monkeys, direct recording of neuron activity of the GPi during a decision-making task showed a relation between the firing rate of neurons in this region and contextual variations in the task (compared with choice itself)^34^. Our results are aligned with a domain-general account of the importance of these subcortical structures in prioritising choice attributes most relevant for adequate social behaviour.

Finally, we found that lesions disrupting the anterior segment of the right arcuate fasciculus, the left cingulum and the forceps minor, resulted in an impaired behavioural updating in response to new congruent negative information. Negative information weighs more than positive information in person perception and the greatest updating occurs when a previously “good” impression changes to a “bad” impression^38^. The latter is thought to occur because negative contrasting evidence captures more attention and engagement, thus, weighing more heavily on impressions of others^39^. Interestingly, in our task, we only found significant results for a negative congruent condition (untrustworthy face later paired with an untrustworthy sentence). One possibility is that updating in response to negative congruent information may require sensitivity to subtle changes in the magnitude of evidence (behavioural descriptions weighing more than facial information) in the absence of a contrasting signal. This could make this specific contrast more sensitive to impairment. Importantly, our findings closely match white matter tracts subserving the structural connection of cortical regions described as associated with updating to new social information (such as in ^14,40^).

One common feature of these different tracts is that they connect prefrontal regions to other association cortices^41^, specifically, mPFC with posterior cingulate cortex, IFG with temporoparietal regions and homologous mPFC through the corpus callosum. Crucially, however, our results advocate for the impact of white matter disconnection on brain function related to social behaviour, which has been largely understudied compared to other cognitive functions (for instance, language, visuospatial attention and memory^42^). Additionally, individual structural anatomical connections have been shown to predict symptom recovery after stroke^43^, possibly providing a relevant idiosyncratic parameter for estimating long-term cognitive sequelae in these patients. Lastly, our findings suggest that impairments in social behaviour may occur in the absence of prominent cortical lesions and, consequently, remain under-detected by clinicians when not anticipated by existing anatomical models.

Limitations of our study include that disconnection maps were indirectly derived instead of directly measured for each patient, our sample was recruited in a tertiary stroke unit which may not be representative of stroke population and only Caucasian participants were included which limits generalisation to other ethnic groups. Finally, behavioural effect sizes obtained for significant voxels were from the same sample used in the structural analysis and should be, therefore, interpreted cautiously.

In conclusion, we showed that impaired use of cues for social behaviour occurs after lesion to subcortical structures and that lesions disrupting communication between specific distant cortical regions impair the adjustment of behaviour to changes in social context. Additionally, we showed that anterior temporal and insular regions are essential for unbiased perception of social traits in others. Our findings extend prevailing localisationist views of social cognitive functions by demonstrating that specific structural disconnections may also contribute to impaired social behaviour. How these impairments evolve in the long-term after stroke remains an unanswered question that future studies should address.

## Acknowledgements

We would like to thank Santa Casa da Misericórdia de Lisboa for their collaboration in the recruitment of the healthy control sample.

## Funding

This research study was funded by Fundação para a Ciência e a Tecnologia (2021.04582.BD, DOI: https://doi.org/10.54499/2021.04582.BD).

## Disclosures

Nothing to report.

## Data Availability Statement

The data are not publicly available due to their containing information that could compromise the privacy of research participants.

## Supplementary Materials

### Supplementary Results

**Supplementary Table 1.** Mean scores and standard deviation of neuropsychological assessment tests for each group of patients.

| Domain | Test | M | SD |
|---|---|---|---|
| Memory | Logical Memory | -0.76 | 1.51 |
|  | California Verbal Learning Test | -2.17 | 1.71 |
| Executive | TMT B-A | -0.90 | 0.82 |
|  | Stroop interference | -0.68 | 0.80 |
|  | Digit Span backwards | -0.74 | 1.39 |
| Attention | TMT A | -0.50 | 1.10 |
|  | Digit Span forward | 0.00 | 1.33 |
| Language | Token Test | 0.33 | 0.70 |
|  | Snodgrass and Vanderwaart | 35.85 | 0.57 |
| Others | Calculus | -0.61 | 1.64 |
|  | Benton Face Recognition | 45.58 | 4.00 |

*Note:* TMT B-A – Trail Making Test B-A; TMT A – Trail Making Test A. Values represent z-scores, except Snodgrass and Vanderwaart (maximum 36) and Benton Face Recognition (maximum 54) in which values represent raw scores.

**Supplementary Table 2.** Correlation between task measures and age and education.

| Correlations | Education [95%CI] | df | *t* | *p* | Age [95%CI] | df | *t* | *p* |
|---|---|---|---|---|---|---|---|---|
| Trait inference task |  |  |  |  |  |  |  |  |
| Dprime | **R=.24** [.04-.43] | 87 | 2.34 | **.02** | R=-.19 [-.38- .01] | 87 | 1.85 | .07 |
| Criterion | **R = -.23** [-.42 - -.02] | 87 | -2.17 | **.03** | R=.09 [-.12-.29] | 87 | 0.86 | .39 |
| Abs Criterion | R = .08 [-.13 - .28] | 87 | 0.71 | .48 | R = .11 [-.1 - .31] | 87 | 1.06 | .29 |
| Trustor Sentence |  |  |  |  |  |  |  |  |
| sentence x face ratio | R = .21 [-.01, - .41] | 79 | 1.90 | .06 | R = -.11 [-.31, .12] | 79 | -0.97 | .34 |
| Change: Untrustw x Good | R = -.03 [-.24, .19] | 79 | -0.23 | .82 | R = .01 [-.21, .22] | 79 | 0.06 | .96 |
| Change: Untrustw x Bad | R = -.17 [-.38, .05] | 79 | 1.54 | .13 | R = .1 [-.13 , .31] | 79 | 0.85 | .40 |
| Change: Trustw x Good | R = -.08 [-.29, .14] | 79 | 0.71 | .48 | R = -.01 [-.23, .21] | 79 | -0.10 | .92 |
| Change: Trustw x Bad | **R = -.30** [-.49, -.09] | 79 | -2.82 | **.01** | R = .12 [-.11, .33] | 79 | 1.03 | .31 |

*Note:* R = Person correlation; Abs Criterion - absolute value of Criterion; Untrustw x Good – change from baseline when an ‘untrustworthy’ face was later paired with a trustworthy sentence; Untrustw x Bad - change from baseline when an ‘untrustworthy’ face was later paired with an untrustworthy sentence ; Trustw x Good - change from baseline when a ‘trustworthy’ face was later paired with a trustworthy sentence; Trustw x Bad - change from baseline when a ‘trustworthy’ face was later paired with an untrustworthy sentence. Significant correlations are highlighted in bold.

#### Social perception

**Supplementary Fig. 1.**
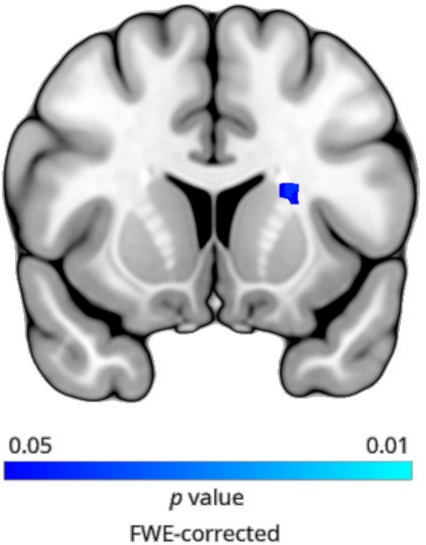
Statistical map showing lesion to the left anterior corona radiata associated with lower *Dprime* scores. Cold colours represent negative direction of associations.

##### Trustor sentence

**Supplementary Fig. 2.**
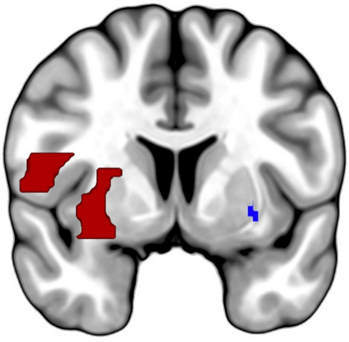
Lesion of patient “***a***” in red shows contralateral overlapping with significant voxels associated with decreasing sentence vs. face ratio (blue).

#### Results from the joint analysis

Results from the joint analysis were identical to the results of separate hemispheric analysis in the Trait inference task (Supplementary Fig. 3). For the Trust Game sentence task, results were similar but did not survive FWE correction and were all only marginally significant (Supplementary Fig. 4 and 5). These latter results are in line with predictions from the ‘partial injury problem’ in which when several functional structures are associated with the behavioural impairment, statistical power of voxel-based analysis is lower because injury to only one of the relevant structures would act as counter-example for statistically identifying the other relevant structure^28^.

##### Social perception (joint analysis)

**Supplementary Fig. 3.**
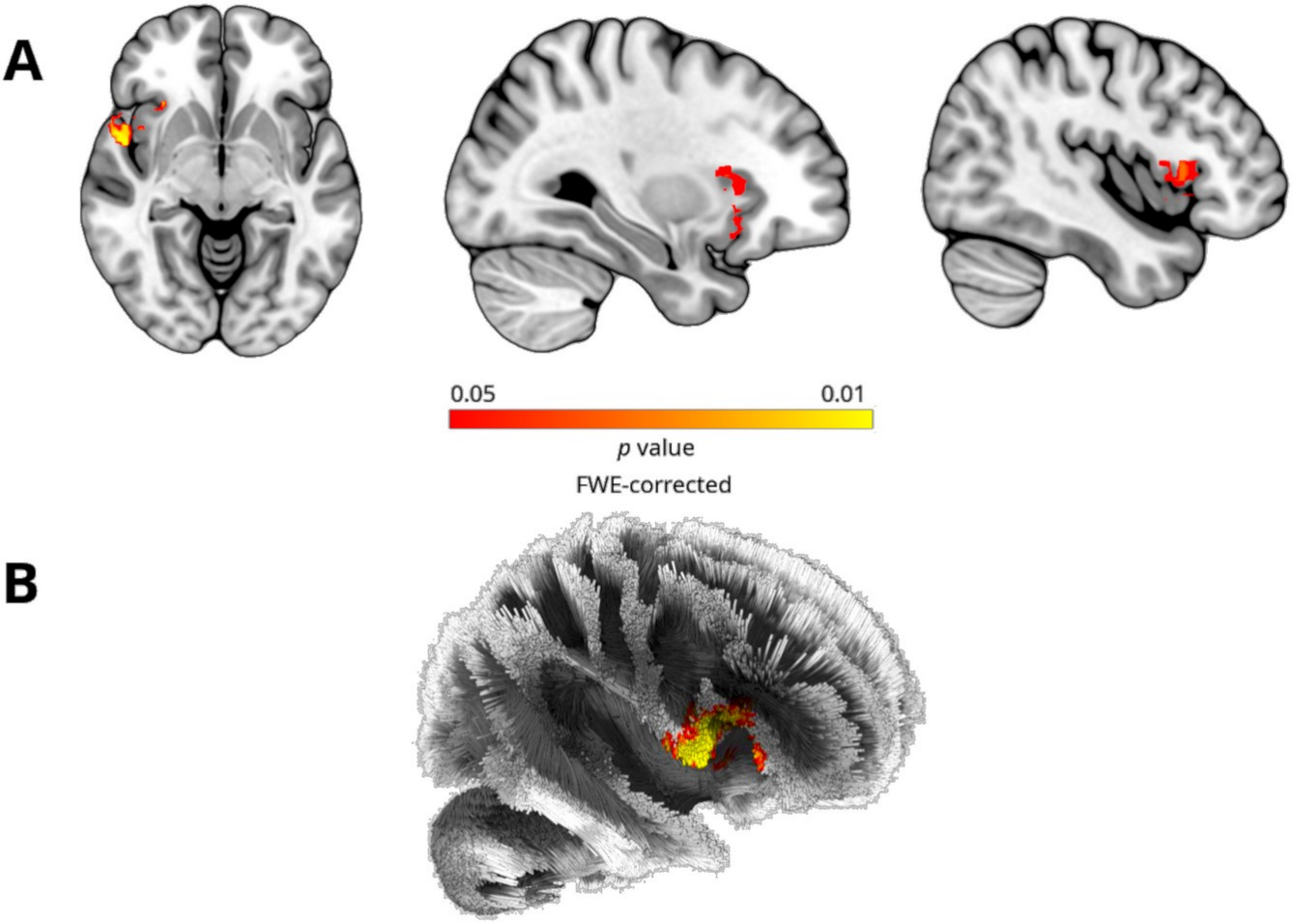
Results from the joint analysis (left and right lesions together) **a**. statistical map of regions and **b**. disconnection significantly associated with increases in absolute Criterion values. Hot colours represent positive direction of associations.

##### Trustor sentence (joint analysis)

**Supplementary Fig. 4.**
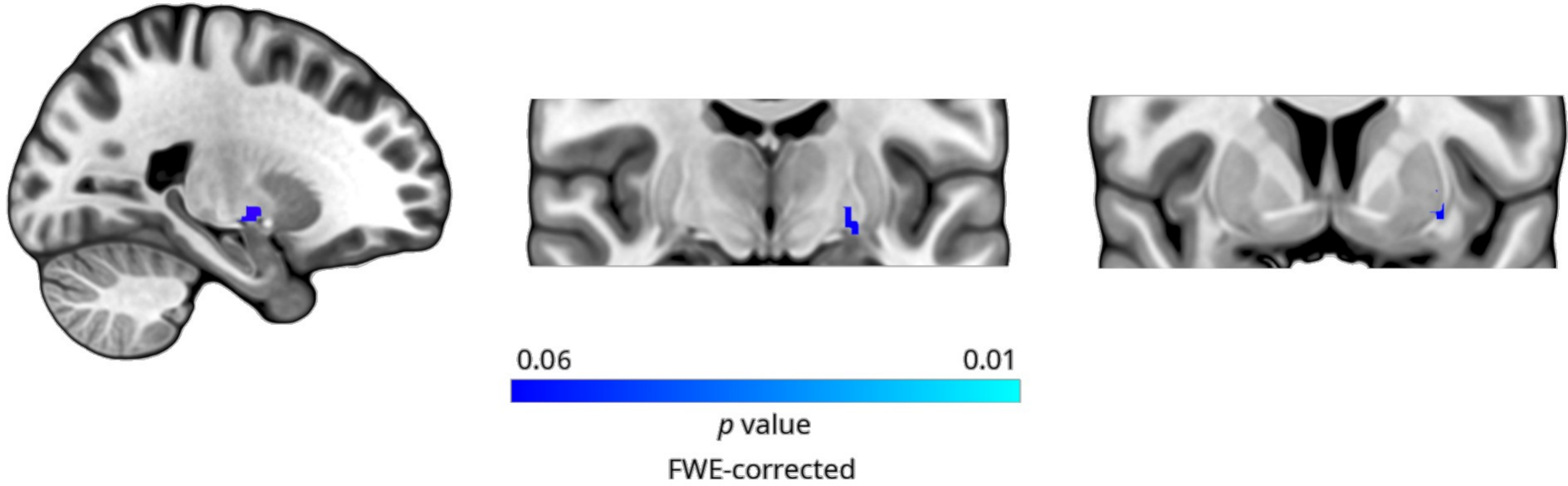
Results from the joint analysis (left and right lesions together) did not survive multiple comparison (note the colour bar values, p<.10 FWE-corrected). Statistical map showing lesion topography associated with decreases on the sentence vs. face ratio. Cold colours represent negative direction of associations.

**Supplementary Fig. 5.**
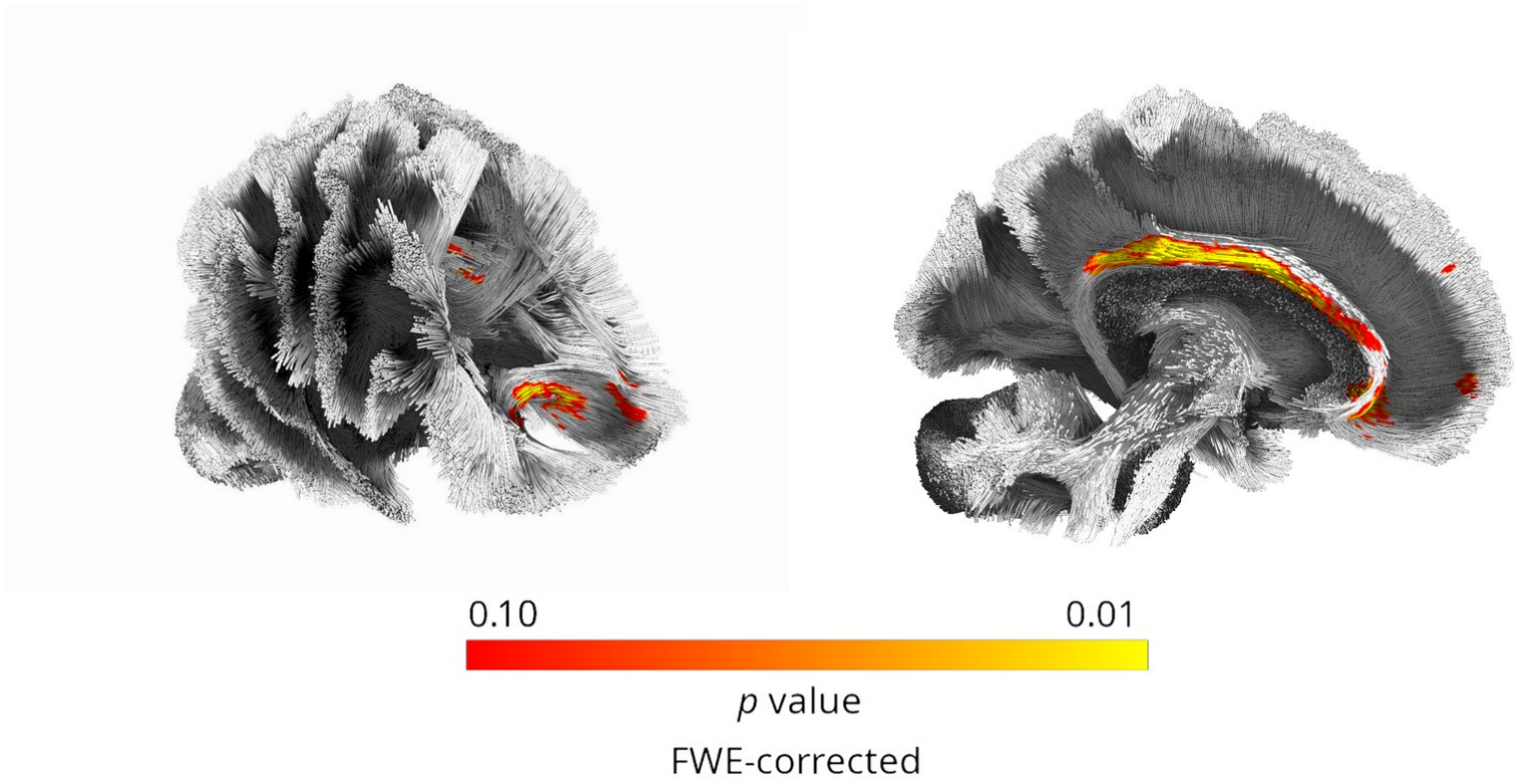
Results from the joint analysis (left and right lesions together) did not survive multiple comparison (note the colour bar values, p<.10 FWE-corrected). Statistical map showing disconnection of the left cingulum associated with positive change when an ‘untrustworthy’ face was later paired with an untrustworthy sentence. Hot colours represent positive direction of associations.

## Notes

### Competing Interest Statement

The authors have declared no competing interest.

